# Functional Evidence of Human Magnetoreception: An Implicit Multisensory Approach

**DOI:** 10.64898/2026.12.11.772416

**Authors:** Lara C. Krisst, Isaac A. Hilburn, Mike Grimmer, Daw-An Wu, Björn Keyser, Matthew Torres, Shin Shimojo, Joseph L. Kirschvink

**Affiliations:** Division of Biology & Biological Engineering, California Institute of Technology, Pasadena, CA, 91125, USA; Division of Geological & Planetary Sciences, California Institute of Technology, Pasadena, CA, 91125, USA; Applied Physics Systems, 27622 Commerce Oaks Drive, Oak Ridge North, TX 77385, USA

**Keywords:** Human magnetoreception, random-dot kinematograms, multisensory integration

## Abstract

Many animals use Earth’s magnetic field for orientation, but its role in human perception remains unknown. Previous studies recording electroencephalography have shown neural responses to constant-strength geomagnetic field rotations (clockwise, counterclockwise, stationary). Without behavioral evidence, however, the functional significance of this system remains unresolved. In the present studies, we tested whether unconscious magnetic field information can be integrated with visual information in an implicit learning paradigm to influence perceptual decision-making. In two experiments using a random-dot motion task, we found a visual response bias opposite to the direction of the magnetic field rotation. Participants judged visual motion during active magnetic rotations, during an inactive sham condition and, in a second experiment, during radio-frequency exposure similar to that known to disrupt the magnetic compass of many animals. When the stimuli had no coherent visual-motion direction at 0% coherence, participants more often responded perceiving motion opposite the direction of magnetic field rotation in both experiments despite participants reporting no awareness of magnetic stimulation. Findings in the second experiment supported attenuation during radio-frequency exposure. Together, these findings suggest that geomagnetic information may contribute to behavior without producing a recognizable magnetic sensation, warranting further investigation of its role in perception and decision making.

## I. Introduction

### Background

Geomagnetic sensing for orienting, migration, and navigation is well-documented across a wide range of vertebrates and invertebrates, including birds, fish, sea turtles, amphibians, and insects^1–4^. Despite extensive evidence for magnetoreception in animals, behavioral evidence for a functional human magnetic sense has remained elusive and difficult to replicate^5–8^. To investigate human magnetoreception in an approach that did not require conscious awareness of geomagnetic cues or any explicit behavioral task, Wang et al.^9^ recorded electroencephalography (EEG) activity during controlled magnetic field manipulations. They demonstrated that exposure to earth-strength magnetic field rotations in the local geomagnetic range triggered a marked decrease in the amplitude of the EEG alpha waves. This type of event-related alpha desynchronization (alpha ERD) is broadly associated with sensory detection and attentional reorienting across sensory modalities^10–13^, suggesting that the human neurophysiology has a sensory system capable of responding to ecologically relevant geomagnetic cues. As nothing gets into the brain without sensory transduction, the Wang et al.^9^ result provides evidence that humans must also possess a magnetoreceptive sensory pathway like those known in many other migratory and homing animals.

Even though participants did not report consciously detecting the slowly-rotating magnetic field, the EEG findings of Wang et al.^9^ also show that information about the geomagnetic field can be processed unconsciously. However, because EEG alone was used to probe neural responses to magnetic field changes, without any behavioral task, the functional significance of the neural response they found remains unresolved. In the present study, we therefore adopted a psychophysical approach that draws on methods developed to investigate unconscious sensory processing and implicit learning. Specifically, we aimed to test whether magnetic field information can be integrated with visual and auditory information to influence perceptual decision-making through multisensory integration.

#### Objective and Hypothesis

Building on previous work on implicit cross-modal integration, we examined whether implicit magnetoreceptive information can influence visual motion perception. Under most conditions, vision is the dominant sense when perceiving motion. However, multisensory integration research has shown that cue weighting is not fixed. For example, when visual information becomes noisy or unreliable, other senses can be recruited to aid in perception by reweighting alternate sensory cues^14^. From a Bayesian standpoint, sensory cues are weighted according to reliability, alongside prior expectations^15,16^. A well-studied instance of this phenomenon of cue reweighting has been shown in visual and vestibular perception, where the brain upweights proprioceptive information when visual information becomes less reliable, and vice versa^17–19^. Likewise, several species of animals have been shown to use magnetic cues when other navigational information is insufficient^20–22^. To examine whether this phenomenon exists in humans, we manipulated the signal to noise ratio of visual motion information and tested whether impoverishing this sensory modality results in recruitment of magnetosensory information. This was operationalized by having participants perform a random dot kinematogram (RDK) right-left visual motion discrimination task^23^ while a magnetic field rotated clockwise, counterclockwise, or remained fixed.

Critically, participants received trial-by-trial feedback post-choice in which their left/right responses were evaluated, unbeknownst to them, relative to the magnetic field rotation instead of the usual visual information. This is a standard psychological technique which enables participants to implicitly learn sensory associations outside of conscious awareness. We hypothesized that the brain might rely on subconscious geomagnetic information when judging visual motion if visual information is ambiguous. Specifically, during conditions of visual uncertainty (0% coherence (0c)), learned geomagnetic cues would influence perception, an effect not predicted in the control (Sham) condition. In a second experiment we sought to test whether this effect can be attenuated by exposure to weak, VHF-band radio waves (RF), a manipulation known to disrupt magnetoreception in animals^24–29^.

## **II.** Experiment 1. Magnetic Field Rotations

### Method

#### Procedure

While seated in a magnetically controlled chamber, participants were presented with visual stimuli on a computer monitor positioned outside the chamber. The monitor could be viewed through a copper mesh window in the East wall of a Faraday tent. To assess visual motion perception, a random dot kinematogram (RDK) was shown to participants. The RDK, consisting of moving dots on the screen, was presented at two coherence levels, 60% coherence (60c) and 0% coherence (0c). At trial start the RDK stimulus was shown to participants for 350ms, concurrent with changing (or not changing) the direction of the magnetic field over a duration of 100 ms (replicating the field change parameters used by Wang et al.^9^). Throughout all experiments, the magnetic field intensity remained approximately constant at the ambient, local field intensity inside the lab (similar to Wang et al.^9^). The task included three magnetic field rotation conditions, clockwise rotation (CW), counterclockwise rotation (CCW), and static (Fixed). During the Fixed condition, the magnetic field remained in the same orientation as the previous trial. There were 3 blocks of approximately 145 trials in each condition. In the first block, visual stimuli were presented at 60c, providing reliable visual motion direction information. In the second block, visual stimuli were presented at 0c (i.e., no net motion signal). The magnetic field rotated in both the first (60c) and second (0c) block. The third block was identical to the second block (0c), except that the current flowed anti-parallel through the paired double windings of the magnet coils, thereby yielding no field change but producing identical thermal artifacts. Thus, during these sham blocks, the magnetic field remained static and oriented in the local, ambient direction throughout the entire block. Sham blocks served as an important control condition, a minimum standard used in magnetoreception experiments in animal navigation and magnetic orientation literature^30^. In a two-alternative forced-choice (2AFC) paradigm, participants were instructed to report the perceived direction of visual motion via a push-button box. (See task schematics in Figure 1a. and 1c.)

**Figure 1.**
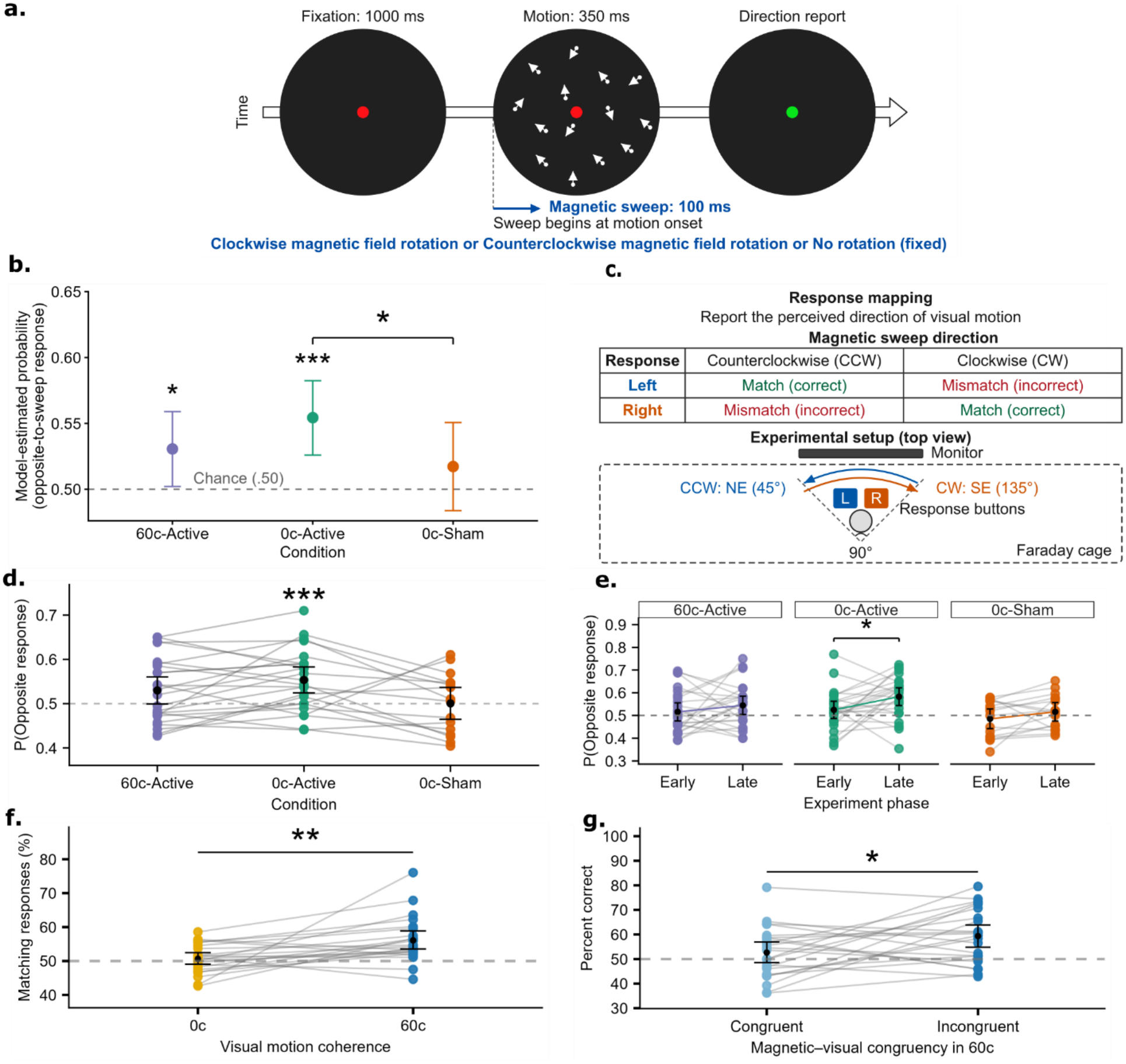
Experimental design and behavioral results for Experiment 1. **a.** Trial sequence: 1,000-ms fixation, 350-ms random-dot motion stimulus, and visual-direction report, with a 100-ms clockwise (CW) or counterclockwise (CCW) magnetic sweep began at visual-stimulus onset; on fixed trials, the field remained stationary. **b.** Model-estimated probability of responding opposite to the magnetic sweep from a trial-level binomial mixed-effects model. Asterisks above each condition indicate two-sided model-based differences from chance. The bracket marks the active 0c–Sham comparison (*p* = .032). **c.** Response mapping and apparatus. Magnetic sweeps traversed a 90° arc between northeast and southeast; fixed trials retained the preceding sweep’s endpoint. **d.** Individual opposite-response probabilities across conditions; lines connect participants across conditions, and black dots and error bars indicate means, and 95% confidence intervals. **e.** Opposite-response probabilities during early and late trials, divided at each session’s fixed midpoint. The bracket indicates the increase in 0c (Holm-adjusted *p* = .014). **f.** Responses matching the programmed visual motion direction, rather than magnetic sweep direction, increased from 0c to 60c coherence (two-sided paired p = .0035. **g.** Visual motion accuracy at 60% coherence was higher when visual and magnetic directions were incongruent than congruent (paired *p* = .035). In d-g, lines connect participants and black dots indicate means. Error bars show 95% confidence intervals; dashed lines mark chance (.50 or 50%). Asterisks indicate *p < .05; **p < .01; ***p < .001.

Without any prior information regarding the experimental design, participants received trial-by-trial audio feedback while they reported their visual motion judgements via push-button. Unbeknownst to participants, the audio feedback was tied to the magnetic field’s sweep direction; post-experiment funnel debriefing indicated participants were unaware of the association.

### Results – Experiment 1

We hypothesized that if geomagnetic information integrates with visual motion perception, the magnetic field rotations should systematically bias visual responses during active stimulation. Further, this bias effect should be absent when the magnetic manipulation is not present (sham). When examining the responses for clockwise and counterclockwise sweeps, our results indicated that perceived visual motion tended to shift in the direction opposite the sweep. A response opposite to the magnetic field rotation was defined as choosing left following a clockwise sweep or right following a counterclockwise sweep. Responses were recoded relative to sweep direction, and P(sweep-opposite) was calculated as the proportion of opposite responses, allowing clockwise and counterclockwise trials to be combined within a common directional reference frame.

#### Mixed-effects Model

To test whether active magnetic stimulation increased the probability of participants responding opposite to the sweep, we fit a binomial mixed-effects model with trial type as a predictor and participant as a random intercept. This accounted for the fact that some participants responded opposite to the sweep more often than others, rather than treating each trial as a fully independent observation.

Unlike analyses based on participant averages, this approach uses every trial while accounting for repeated observations from the same participant, providing a stronger test of condition effects. Consistent with this prediction, the model revealed an effect of magnetic field sweep (Figure 1b.). The estimated probability was 55.4% in 0c, 53.1% in 60c, and 51.7% in Sham. Twenty-four participants contributed data in the 60c and 0c conditions, whereas 16 contributed data in the sham condition. Two-sided model-based tests against chance (P = 50%) indicated that the estimated probability of an opposite-to-sweep response was significantly above chance in 60c (z = 2.10, p = .036), and 0c (z = 3.73, p < .001), but not sham (z = 1.01, p = .314). First, we compared 60c with 0c to test whether the effect was greater under lower visual certainty while stimulation remained active. This did not differ significantly between 60c and 0c (OR = 1.10, *z* = 1.61, *p* = .108). The main comparison, planned before examining the results, tested whether opposite-to-sweep responding was more frequent during the active magnetic field condition than in sham, where visual coherence was 0c in both conditions. Results show that opposite-to-sweep responding was higher in 0c than sham (OR = 1.16, *z* = 2.15, *p* = .032).

#### Participant Level Analysis

Two-sided one-sample t tests against chance (*P* = .50) showed that opposite-to-sweep responding was significantly above chance in the 0c condition (M = .554, SD = .069), t(23) = 3.79, p < .001, 95% CI [.524, .583], d = 0.77 (See Figure 1d.). The effect did not reach significance in 60c (M = .530, SD = .073), t(23) = 2.02, p = .056, 95% CI [.499, .561], d = 0.41, and was absent in Sham (M = .501, SD = .067), t(15) = 0.03, p = .974, 95% CI [.465, .536], d = 0.01 (Figure 1d.).

#### Implicit Associative Learning Manipulation

To test whether sweep-opposite responding changed over the course of Experiment 1, each session was divided at its fixed midpoint, and trials were classified as early or late. A trial-level binomial generalized linear mixed-effects model was fitted with trial half, condition, and their interaction as fixed effects and participant as a random intercept. Omnibus Wald tests indicated a significant overall increase in sweep-opposite responding from early to late trials, χ²(1) = 9.10, *p* = .003. Neither the main effect of condition, χ²(2) = 5.29, *p* = .071, nor the trial half × condition interaction, χ²(2) = 1.32, *p* = .517, was significant. Holm-adjusted within-condition contrasts showed that sweep-opposite responding increased significantly in 0c, from 52.5% during early trials to 58.4% during late trials, OR = 1.27, *z* = 2.83, *p* = .014, but was not significant in 60c (51.6% to 54.4%), OR = 1.12, *z* = 1.34, *p* = .358, or Sham (50.2% to 53.3%), OR = 1.13, *z* = 1.20, *p* = .358, respectively (See Figure 1e.).

Thus, sweep-opposite responding increased across the experiment overall, with the clearest within-condition increase in 0c; however, there is no evidence to suggest a difference between conditions. Figure 1e provides a descriptive visualization of learning by comparing sweep-opposite response probabilities during the early and late phases of the experiment (first and second halves of sweep trials).

Although participants were not told about any magnetic contingency, the results are consistent with the possibility that trial-by-trial feedback provides an implicit associative learning signal that can gradually increase the weighting of reliable (but unconscious) cues under conditions of visual uncertainty.

#### Validating the Visual Stimuli

To validate the RDK manipulation, we measured participants’ reports of perceived visual motion as the strength of the motion signal became stronger. We calculated each participant’s percentage of responses matching the programmed visual-motion direction at each coherence level.

We quantified the percentage of responses matching the programmed motion direction at each level of visual motion coherence. Following standard RDK methodology, the designated coherent motion was selected independently of the coherence level^31^. Two-sided one-sample t-tests showed that at 60% coherence, where coherent motion was physically present, the percentage of responses matching the programmed motion direction was significantly greater than chance (M = 56.1, SD = 6.7), t(22) = 4.36, p < .001. In contrast, at 0% coherence, where no coherent motion signal was present, the percentage of responses matching the programmed motion direction did not differ from chance (M = 50.5, SD = 4.3), one-sample t-test, t(23) = 0.58, p = .568. Across the 23 participants completing both coherence conditions, the percentage of responses matching the programmed motion direction increased significantly from 0% to 60% coherence according to a paired-samples t-test, t(22) = 3.27, p = .0035 (See Figure 1f.). One participant lacked usable trials in the 60% coherence condition and was therefore excluded from paired comparisons. All other analyses included all available trials.

Accuracy at 60% coherence was lower than typically expected for an RDK task, possibly because the copper-mesh viewing window slightly reduced visual clarity. Nevertheless, performance remained above chance, indicating that the stimulus provided usable, albeit relatively weak, directional information.

We also examined visual motion accuracy by magnetic-visual congruency in the 60c condition Figure 1g.). Trials were classified as either congruent or incongruent, wherein congruent trials were those in which the magnetic field rotation direction and visual motion direction were the same (Counterclockwise–Left or Clockwise-Right), whereas incongruent trials were those in which the magnetic field direction and the visual motion direction were opposite (Counterclockwise–Right or Clockwise–Left). At 60c, the visual stimulus contained an objectively correct motion direction, allowing responses to be scored as correct or incorrect. A two-sided paired-samples t-test across 23 participants showed higher accuracy on incongruent trials, t(22) = 2.24, p = .035, with a mean within-participant increase of 6.72 percentage points, 95% CI [0.51, 12.93]. Across all eligible trials, accuracy was 59.3% for incongruent trials and 52.7% for congruent trials. This pattern is consistent with a response bias opposite to magnetic field rotation.

### **III.** Experiment 2 - Magnetic Field Rotations + RF Exposure

Having established a sweep-dependent behavioral effect in Experiment 1, we conducted a second experiment using an identical protocol with the addition of adding semi-continuous, single-frequency radio-wave (RF, 40 MHz) exposure. We chose 40 MHz because it is in the middle of the range of frequencies known to affect the magnetic compass response in migratory animals^26^.

## Method

### Procedure

Experiment 2 is identical to Experiment 1, with the exception of an additional radio-frequency exposure (RF) condition (See Figure 2a.). As in Experiment 1, participants were presented with 0c visual motion and concurrent magnetic field rotations (or no field change) on each trial, but in the additional RF block a semi-continuous, 40 MHz RF signal (0.6 – 4.0 V/m, or ∼ 2-13 nT in the far-field) was turned on for the duration of the block. Participants completed four blocks in the following order: 1) 60c, 2) 0c, 3) 0c + RF, 4) 0c + Sham.

**Figure 2.**
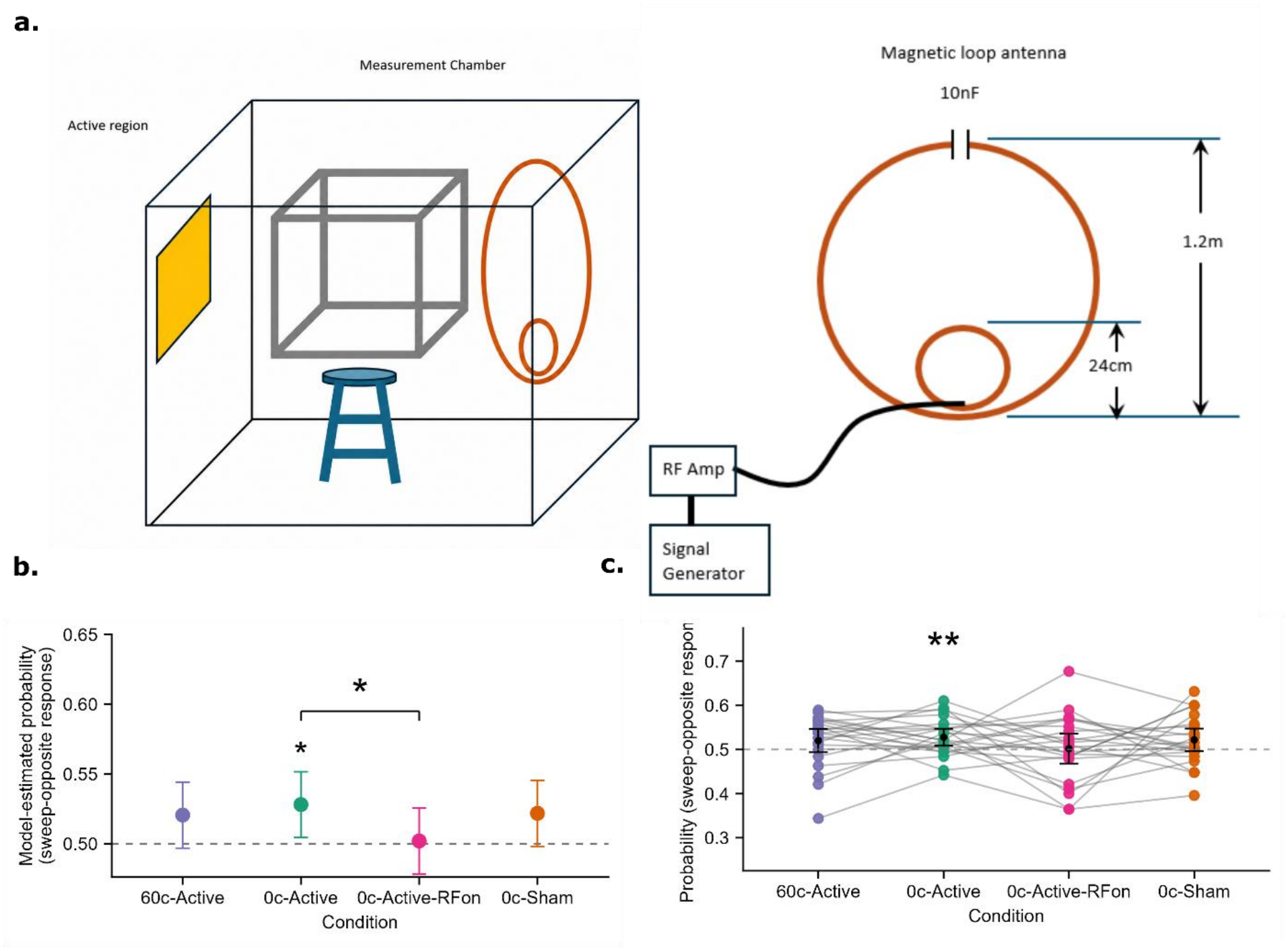
Experimental design and behavioral results for Experiment 2. **a.** Schematic of the loop antenna design for radio-frequency (RF) exposure (see Supplemental Figures 1 and 2). **b.** Model-estimated probabilities of responding opposite to the magnetic sweep in 60c-Active, 0c-Active, 0c-RFon, and 0c-Sham conditions; error bars show 95% confidence intervals. The asterisk above 0c-Active denotes a two-sided difference from chance (*p* = .018), and the bracket denotes the one-sided 0c-Active–0c-RFon comparison (*p* = .043). **c.** Individual probabilities of responding opposite to the magnetic sweep. Lines connect observations from the same participant; black dots and error bars show condition means and 95% confidence intervals. Dashed lines in b and c indicate chance (*P* = .50).

### Results - Experiment 2

#### Mixed-effects Model

A trial-level binomial generalized linear mixed-effects model tested whether opposite-to-sweep responding differed across conditions in Experiment 2, with condition as a fixed effect and participant as a random intercept (Figure 2b.). The omnibus effect of condition was not significant, Wald χ²(3) = 3.18, *p* = .365. Two-sided model-based comparisons against chance (*P* = .50) indicated that opposite-to-sweep responding was not significant in 60c (52.0%, *z* = 1.69, *p* = .091), was significantly above chance in 0c (52.8%, *z* = 2.32, *p* = .021), but was not for the RFon (50.2%, *z* = 0.16, *p* = .875) or Sham (52.2%, *z* = 1.80, *p* = .072) conditions. Because Experiment 2 served as a confirmatory test of directional predictions established from Experiment 1 before the Experiment 2 results were examined, the prespecified between-condition contrasts were evaluated using one-sided tests in the predicted direction. Opposite-to-sweep responding was significantly greater in 0c than RFon (OR = 1.11, *z* = 1.69, one-sided *p* = .046). However, 0c did not differ significantly from Sham (OR = 1.03, *z* = 0.41, one-sided *p* = .343), or from 60c (OR = 1.03, *z* = 0.49, one-sided *p* = .313). Thus, the confirmatory analysis supported the predicted attenuation of the opposite-to-sweep effect during RF stimulation but did not confirm the predicted active-versus-Sham or certainty effects. At the participant level, a two-sided one-sample *t*-tests against chance (*P* = .50) showed a significant response bias opposite to the direction of magnetic field rotation in the 0c condition (*M* = .528, *SD* = .043), *t*(21) = 3.03, *p* = .006, 95% CI [.509, .547], *d* = 0.65 (Figure 2c.). Responses did not differ significantly from chance in 60c (*M* = .520, *SD* = .060), *t*(21) = 1.59, *p* = .128, 95% CI [.494, .547], *d* = 0.34; RFon (*M* = .502, *SD* = .076), *t*(21) = 0.12, *p* = .909, 95% CI [.468, .536], *d* = 0.02; or Sham (*M* = .522, *SD* = .058), *t*(21) = 1.78, *p* = .090, 95% CI [.496, .547], *d* = 0.38.

## **IV.** Discussion

Our experiments indicate that geomagnetic cues were associated with a bias in perceptual judgements under visual uncertainty, in the absence of conscious awareness. The present study provides the first psychophysical evidence that the geomagnetic field supplies the human brain with a subconscious spatial reference frame and provides additional evidence for a functional magnetic sense. Critically, the behavioral effect observed in Experiment 1 showed a similar directional pattern in Experiment 2 using the same paradigm. The attenuation of the behavioral effect with exposure to RF in Experiment 2 is consistent with the idea that the observed bias reflects magnetic processing rather than sensory or decisional artifacts, employing an RF-sensitive compass system like that in many migratory and homing animals, except that the underlying neural process found by Wang et al.^9^ is polar, not axial. Across experiments, participants show a reliable tendency to report motion direction opposite the direction of magnetic field sweep at 60c, then a stronger trend at 0c, and no effect in the Sham condition; consistent with the prediction that the bias depends on an active magnetic signal and is more pronounced in the absence of reliable visual cues. As noted below, the deflection of the unanchored visual system in the direction opposite to the magnetic field sweep would be expected if the brain were transiently using the magnetic reference frame as a primary orientation cue. Trial-level mixed-effects modeling confirmed the within-condition, sweep-dependent bias in the active magnetic field rotation conditions, whereas sham trials showed no systematic dependence on sweep direction. This goes against a decisional artifact and is consistent with a magnetic effect.

While the evidence comparing active versus sham conditions is suggestive, it does not establish a definitive causal relationship. The modest size of the bias we see may partly reflect how visual motion is represented at 0c, which is not equivalent to the absence of a motion signal, or the absence of motion-related neural activity. Compared with a blank or static display, the 0c condition can generate substantial motion-related population activity, but that activity is distributed across neurons tuned to different directions rather than consistently favoring one direction. In this context, perceived direction depends on the relative activity across these populations, not simply the total strength of the responses. A weak magnetic signal might therefore have a small influence within an already active, noisy visual-motion representation, resulting in a modest behavioral bias. On this interpretation, the 0c condition provides directionally ambiguous motion input, not an absence of visual information. This also holds true in 60c.

### Challenges in Studying an Unconscious Sense

Unlike visual, auditory, or tactile stimuli, which typically result in a particular phenomenological experience when presented above a threshold, magnetic information does not appear to produce any conscious perception in humans. This presents a methodological challenge. If humans cannot consciously detect geomagnetic information, how can its influence be assessed using traditional psychophysical approaches that rely on explicit reports? Research on multisensory integration, however, provides a framework for testing this possibility^32^. It is evident from the multisensory and crossmodal integration literature that perception can emerge from the integration of information across multiple sensory inputs or modalities, and that signals from one sensory pathway can modulate processing in another. Consequently, if magnetic information can be shown to integrate systematically with visual or auditory information, this would provide evidence that ecologically relevant geomagnetic cues are processed in a shared perceptual framework, rather than solely an isolated physiological pathway distinct from perception. There are plenty of examples of sensory cues influencing vision. Classic examples of multisensory integration include the influence of auditory information on visual perception, as in the McGurk Effect and the sound-induced flash illusion^33,34^, the visual influence on auditory information as in the ventriloquist effect^30^, the vestibular influence on visual motion perception^35^, and auditory influences on visual motion^36–38^.

Importantly, a sensory signal need not reach conscious awareness to contribute to perception and thereby influence behavior. Numerous studies have shown that sensory information can influence perception and behavior even when not consciously accessible. For example, patients with blindsight can discriminate visual stimuli in their visual field at above chance levels, despite reporting no conscious awareness of the stimuli^39,40^. Another study found that the perceived location of an unseen visual stimulus was biased toward a consciously perceived sound^41^. Such findings demonstrate that lack of awareness does not imply a lack of sensory processing or sensory apparatus. More importantly, for the present study, they illustrate that interactions occurring below the threshold of awareness do not need to reach conscious awareness to influence perception.

Another route through which information can influence perception and behavior outside of awareness is implicit learning. In implicit learning paradigms, individuals learn about regularities in the environment without being able to explicitly report what they learned. For example, in serial reaction time tasks, participants learn implicit repeating motor sequences and show progressively faster reaction times in the absence of explicit knowledge of the sequence structure^42^. Similarly, in sensorimotor adaptation paradigms, participants recalibrated their movements in response to visuomotor perturbations and continued to exhibit the adaptation aftereffects even when the explicit strategies are removed^43,44^. Another influential implicit learning demonstration is contextual cueing, in which implicitly learned spatial configurations facilitated visual search and predicted target location despite participants having little or no explicit awareness of the predictive regularities that guided their performance^45^.

Additionally, evidence from multisensory cue integration studies further illustrate that associations between sensory signals can be acquired implicitly and can subsequently influence perception. For example, participants can reweight sensory cues and learn crossmodal contingencies without explicit awareness^15,46^. These findings again demonstrate that sensory contingencies can influence perception and behavior outside of awareness.

Together our observations show that geomagnetic information interacts with other sensory modalities in the same way. In the contextual cueing paradigm of Chun and Jiang^45^, repeated implicit spatial configurations predicted target location and helped to facilitate performance despite limited awareness of the predictive relationship. Analogously, in the present paradigm, the magnetic field rotations served as the implicit cue whose predictive value is learned through repeated pairings with the response-contingent feedback.

If this association is learned, a further question is how the magnetic cue biased perceived motion in the direction opposite the field rotation direction. Several perceptual processes could account for the bias opposite to the direction of magnetic field rotation. First, this response bias opposite to magnetic field rotation may reflect an implicit directional reference frame, analogous to induced motion, against which ambiguous visual motion is interpreted^47,48^. Alternatively, magnetic field sweeps generate an internal motion signal, that could shift the perceived direction of dot motion away from the represented magnetic sweep direction, analogous to motion repulsion^49^. A third possibility is that the sweep acts as a learned self-rotation cue, suppressing expected compensatory visual motion and making the opposite direction more salient, analogous to effects reported with vestibular cues^50^. Although these accounts differ conceptually, they all predict that magnetic field sweeps could bias perceived visual motion in the direction opposite the sweep.

An important challenge with magnetoreception research is eliminating any non-magnetic cues, patterns, or signals that could covary with the magnetic field rotations. For example, one alternative explanation for the results is that participants learned some statistical regularity related to the sweep-sequence rather than the magnetic rotation information itself. To examine potential sequence-correlations, we analyzed the trial history for sequence-based strategies like a win-stay/lose-switch strategy and found little evidence showing that participants followed this pattern (See Extended Data 2). Therefore, basic associative learning based on trial sequence order alone is unlikely to explain the results.

Beyond trial-sequence regularities, a separate consideration is that participants could have learned associations with non-magnetic cues associated with the hardware apparatus, like auditory or vibrational artifacts. To avoid such confounds, prior to testing, the research team monitored the chamber for auditory and vibrational artifacts and found no evidence for unintended hardware related signals. Tailored measurements of radio frequency contamination were taken to discount electromagnetic interference. Importantly, the sham control condition strongly argues against this interpretation of the results. When the magnetic field manipulation is cancelled, while all other elements of the experiment are held constant, there is no evidence for either a magnetic sweep-dependent bias, or learning.

Taken together, these controls strongly argue against the concern that humans are in fact exploiting non-magnetic cues as an implicit reference signal.

Our results corroborate the earlier Wang et al.^9^ EEG results and may help bridge the gap between the neural and behavioral data. While the EEG findings demonstrated a neural response to geomagnetic field rotations, this study extends that work by demonstrating, for the first time, geomagnetic directional information can influence human visual motion judgments, suggesting that it may serve as an active component of human orientation. Unlike the EEG study, our behavioral findings provide functional evidence that magnetorecepetive information contributes to human perception. Together, these observations are compatible with the interpretation that geomagnetic information can play a role in multisensory integration processes.

## Supplementary Information is available for this paper

The authors declare that they have no competing interests.

## Author Contributions

The study was conceived, designed, and programmed by LCK. JLK, SS, and DAW provided feedback and oversight throughout the project. IAH programmed all components involving manipulation of the magnetic field. For Experiment 2, MG designed and built the RF manipulation, with critical input from JLK. LCK collected and analyzed the data and drafted the manuscript. JLK and SS provided critical feedback on the final version. All authors contributed to and approved the final manuscript. We thank Daniel Wagenaar for his helpful feedback on the manuscript.

## Supplementary

### General Experimental Apparatus

Both experiments were conducted inside a commercial, electrically grounded, radiofrequency (RF)-shielded tent (∼2 × 2 × 2 m; V Technical Textiles™, Model 6777), designed to minimize external electromagnetic interference while allowing precise control of Earth-strength magnetic fields. The stated shielding range for the ShieldEx^®^ Nora Dell fabric used in this system has an average of < 87 dB from 0.2 GHz – 2 GHz, but we measured good shielding values down to ∼100 kHz.The experimental room and adjacent control room were separated by a thick wall, with a fire-rated duct providing a pathway for electrical, analog, and digital signal connections. Control and signal cables entered the tent through either a grounded backplane or a 1.5-m-long RF-shielded sleeve in its south-facing wall. These connections carried current to the magnet coils, power to the DC-powered LED lighting, analog signals from the fluxgate magnetometer, and digital TTL participant responses from the pushbutton response box. Experiment 2 additionally included connections to the RF loop antenna and RF monitoring probe. Clip-on broadband RF ferrite chokes were placed on all cables before entering the chamber, using a multi-loop figure-eight configuration where possible. The grounded backplane had an exterior RF-shielded cover attached with conductive Velcro. A DC-powered, brushless ventilation fan was located high on the south wall. Participants sat upright on a non-magnetic wooden stool, with their head and upper torso positioned near the center of the uniform-field region and viewed the monitor through a copper-mesh window in the east wall of the tent (0.14-mm hole size, 80 × 80 mesh). Foam padding (∼20 mm thick) around the north–south and east–west coil wire channels provided vibration damping.

### Coil construction

Three nested, orthogonal magnet coil sets (∼1 × 1 × 1 m) built by Claricent^®^ (Münich) generated a highly uniform magnetic field around the participant’s head and upper torso. The coil axes were aligned north–south, east–west, and up–down.

The outermost, vertical axis used 100 cm a square Merritt four-coil configuration^51^, while the two inner horizontal axes used square Helmholtz coil pairs to accommodate participants’ arms, torso, shoulders, and head within the uniform-field region. The vertical (up–down) square Merritt four-coil system had a cross section of 100.2 × 100.2 cm and an overall height of 102.7 cm, measured between the outer edges of the lowest and highest coils. Center-to-center spacing was 37 cm between each outer coil and its adjacent inner coil, and 25 cm between the two inner coils. The next nested set, the east–west Helmholtz pair, had a square cross section of 96 × 96 cm and a center-to-center spacing of 50.5 cm. The innermost set, the north–south Helmholtz pair, had a square cross section of 92 × 92 cm and a center-to-center spacing of 49 cm. Field uniformity in the central region containing the participant’s head was better than 2%^52^. Two independent wire loops were used in each coil allowing both active and sham magnetic stimulation. Parallel currents in each loop generated the active field, whereas antiparallel currents produced the sham condition with no net field while preserving heating and mechanical effects^30^.

### Coil control and active/sham switching

The coils were driven by custom bipolar current power supplies (Claricent^®^), controlled through computer-generated analog voltages from a Measurement Computing^®^ USB-3101-FS digital-to-analog conversion device operating at an output conversion rate of 10 kHz. A computer-controlled relay system enabled switching between active and sham current configurations prior to running an experimental set, while preserving identical electrical loading. Switching occurred during zero current flow, and the relays were located in the control room to avoid providing sensory cues about the sham state. Although three double-pole, double-throw relays are required to switch the three coil axes between active and sham configurations, the relay bank included three identical dummy relays so that an equal number were activated at the beginning of each experimental block. The relay system was controlled through a digital output port on a Measurement Computing^®^ USB1616HS-2 multifunction data acquisition (DAQ) device.

### Magnetic field monitoring and recording

Magnetic fields were continuously monitored using a three-axis orthogonal fluxgate magnetometer probe (MEDA^®^ FVM4000, calibrated for use with a 50-ft CAT5 cable), positioned along the vertical central axis of the coil system, approximately 15 cm above the participant’s head and slightly outside the highly uniform region. The probe produced three corrected analog voltages corresponding to the measured magnetic field components in the X (up–down), Y (east–west), and Z (north–south) directions (±2.5 V; 24.41 µV/nT). These voltages were recorded and streamed to file alongside participant digital TTL responses and experimental event markers using the Measurement Computing USB1616HS-2 DAQ. This allowed verification of field stability and synchronization with behavioral responses and visual-stimulus timing.

### Experimental control and synchronization

Experiments were controlled using two laptops and three DAQ devices. The first laptop controlled the auditory feedback and cues through digital TTL outputs and a speaker connection, as well as the three-axis magnet coils. The USB-3101-FS generated the analog voltages controlling the three Claricent^®^ power supplies. A digital output port on the USB1616HS-2 controlled sham configurations for the magnet coils, audio output, and, in Experiment 2, RF exposure. When not in use, the audio output line to the speaker in the experimental area was configured as a direct short. The fourth analog output channel of the USB-3101-FS generated a +5-V timing signal lasting 100 ms at the start of each experimental trial. The first laptop also recorded the fluxgate voltages, participant TTL responses, and synchronization signal through the USB1616HS-2. A third DAQ device (Measurement Computing^®^ USB-234 analog-input and digital-I/O multifunction DAQ) recorded the synchronization signal on the second laptop, which independently generated and controlled the random-dot kinematogram visual stimuli. Shared timing signals synchronized magnetic stimulation, visual-stimulus presentation, and behavioral recording. A visual image of the apparatus is provided in Supplementary Figure 1 and is similar to that used by Wang et al.^9^.

### Data Cleaning and Exclusion Criteria

Both experiments used the same cleaning procedure: response-alignment errors were corrected against the field sequence and original feedback-based accuracy, with unfillable responses left missing. Participants were excluded if >25% of checkable trials in any condition remained inconsistent. Trial 1 and invalid responses were excluded from analyses.

### Detailed Procedure Experiment 1 - Magnetic Field Rotation

#### Participants

California Institute of Technology students (n = 25) were recruited for participation. Participants ranged in age from 18 to 23 years, included 10 female participants (40.0%) and 15 male participants (60.0%). One participant was excluded from analysis due to a technical malfunction during data collection. Therefore, 24 participants were included in the analyses (n = 24). Informed consent was obtained before each session, and the experimental protocol was approved by the California Institute of Technology Institutional Review Board.

#### Procedure

When using degrees to describe the orientation of the magnetic field in these experiments, the reference frame used is that of the absolute cardinal plane (e.g. 0 degrees = grid north). Participants in the experiment sat facing East (90°), towards the copper mesh window. Thus, the magnetic field declination rotated from an angle of 45° to 135° (NE to SE), or 135° to 45° (SE to NE).

From the reference frame of the participant’s head, the field rotated symmetrically left-to-right or right-to-left. The vertical vector component of the field was kept constant dipping downwards at 60°, close to the local geomagnetic field inclination value in Pasadena, California (58.9°)^9^. The task included three magnetic field rotation conditions, clockwise rotation (CW), counterclockwise rotation (CCW), or static (fixed). Note: we define the term “field rotation” to mean the following: 1) magnetic field directions changed while keeping the field intensity constant, 2) only the horizontal component of the magnetic field, the declination, was being changed during rotation; the vertical component, the inclination, remained fixed and pointed downwards, 3) short-arc (<= 90 degrees), one-way field rotations from a starting direction to an ending direction (e.g. 45° to 135°, or 135° to 45°).

Due to software constraints, transition probabilities were state dependent, namely each trial had only two possible outcomes: 1) a sweep in the direction opposite to that in the preceding trial (clockwise or counterclockwise rotation) or 2) no sweep (Fixed). To keep the field within 45° of its reference orientation, rotations alternated between the two endpoints.

All visual stimuli were generated in MATLAB (MathWorks) using PsychToolbox^53,54^. Visual stimuli were presented on a 60 Hz LCD monitor (Dell U2412M) at a viewing distance of ∼100 cm. The display featured a gray background (25 cd/m) with a centrally located black circular disk (5° in diameter, <0.1 cd/m²) that remained continuously visible during the trial. The motion stimuli were composed of white dots (87.6 cd/m², 0.15° in diameter). These dots were visible only within the black disk. Dots were updated in a temporally staggered manner: each dot appeared for one video frame (16.67 ms) and was then re-plotted after a two-frame delay. On each trial, a direction of coherent motion was randomly selected from 16 orientation bins. Cardinals were excluded to avoid cardinal biases (more precise direction judgements at the cardinals), and because cardinal directions can cause a category bias (up/down/left/right) and in our case, coincide with compass directions (N/S/E/W). The dots moved at a constant speed of 6° per second.

The coherence level, defined as the percentage of dots moving in the designated coherent motion direction, was set to either 60c or 0c on each trial. Following standard RDK methodology, the designated coherent motion was selected independently of the coherence level^31^. Thus, at 0c, no dots moved in the designated coherent motion direction because all dots were replotted randomly on each frame, resulting in the absence of coherent visual motion. Nevertheless, the designated coherent motion direction remained a property of the trial and served as an experimental reference for analysis.

For the visual stimuli we chose 60c because it puts performance in the range of the psychometric function, above chance but below ceiling, i.e., at 60c, participants could judge motion direction above chance, but the task was still difficult enough for another cue to improve or impair performance. Since coherence is a standard way to control visual reliability (low coherence = noisy, unreliable; high coherence = reliable), 60c (medium) makes it possible to detect cue reweighting rather than an all-or-nothing change.

Unbeknownst to participants, the audio feedback was yoked to the magnetic field direction, and participants were unaware of the relationship to the field rotation or direction. This protocol was designed to establish a learned association between field rotation / direction and participants’ motor response. Participants received auditory feedback corresponding to response performance. For example, when participants reported ‘right’ by pressing the “R” button on the push-button box after the field rotated clockwise, they received a “positive” auditory tone indicating a response consistent with the field rotation/position. When participants reported ‘left’ by pressing the “L” button after the field rotated counterclockwise, they received a “discordant” auditory tone, indicating an inconsistent response. Feedback for Fixed trials corresponded to the rotation direction of the previous trial. If, for example, on the prior trial the magnetic field rotated clockwise, an “R” response would be deemed consistent. Consistency, therefore, is related to both field rotation and field direction. The 60c block engaged the participants and functioned as a training block, followed by assessment of the induced paired association of the magnetic field change (or no change) in the subsequent 0c conditions, absent visual motion information.

### Detailed Procedure Experiment 2 - Magnetic Field Rotations + RF Exposure

Having established a sweep-dependent behavioral effect in Experiment 1, we conducted a second experiment using an identical protocol, but with the addition of a semi-continuous, single-frequency radio-wave (RF, 40 MHz) exposure. The RF signal power was monitored (via a spectrum analyzer and E-field near-field probe positioned approximately where a participant’s head would be located) before and after experimental runs (range: -17 dBm – 0 dBm, 0.6 – 4.0 V/m). Experimental runs with RF exposure below -20 dBm (due to technical issues with RF source antenna) were excluded from analyses (n = 1). Previous studies have shown that exposure to both broadband white noise and single frequency, low-level RF signals (100 kHz –80 MHz)^24,25,55^ in animals disrupt magnetoreception. This experiment first provides a replication of our original behavioral finding and then a test for an RF disruption of the human magnetoreceptive sense. Because one would not expect RF exposure to alter auditory or other experimental cues, disruption of the behavioral effect would provide stronger evidence that our finding reflects a magnetic sensitivity rather than a response to some incidental artifact. We report this RF exposure effect on a purely phenomenological basis and make no assertions or conclusions as to the underlying nature of the effect, mechanism, biophysics, etc. in this study.

#### Participants

California Institute of Technology students and other personnel (*n* = 28) were recruited for participation. Participants ranged in age from 18 to 62 years, and included 16 women (57.1%), 11 men (39.3%), and 1 transgender participant (3.6%). Six participants were excluded: three because of technical problems, two because unresolved trial-alignment inconsistencies exceeded the data-cleaning threshold, and one because they did not follow task instructions. The final analysis included 22 participants. Informed consent was obtained before each session, and the experimental protocol was approved by the California Institute of Technology Institutional Review Board.

#### Procedure

Experiment 2 was identical to Experiment 1, with the exception of the radio-frequency exposure (RF) condition. As in Experiment 1, participants were presented with 0c visual motion and concurrent magnetic field rotations (or no field change) in each trial, but in this block a semi-continuous, 40 MHz RF signal (0.6 – 4.0 V/m) was turned on for the duration of the block. Participants completed four blocks in the following order: 1) 60c, 2) 0c, 3) 0c + RF, 4) 0c + Sham. The additional RF condition block was inserted before the Sham block, with the exception of four participants who received the RF block after the Sham block. All other task parameters and feedback contingencies remained the same as in Experiment 1.

#### Radio Frequency Manipulation

The RF shielded chamber was fitted with an RF magnet loop antenna tuned to 40 MHz (Fig. 2a)^56^. Given the dimensions of the RF shielded tent, the tent resonates RF in the 80-160 MHz range. This resonant cavity effect means that RF intensity varies based upon the positioning of the RF source antenna relative to the chamber and to the participant in the ∼40 – 320 MHz frequency range. RF field measurements were made using a Schwarzbeck Mess-Elektronik EFS 7103 active near field E-probe along with an inline EW 7110 DC-separator, positioned at multiple locations within the shielded chamber with the RF loop antenna transmitting at 40 MHz. The RF loop antenna was positioned to optimize (increase through constructive interference) RF levels in the region of the experimental chamber where participants were seated during the experiments (active region in Fig. 2a). RF exposure levels were then calibrated to comply with the occupational exposure safety guidelines (ICNIRP 2020). See image of apparatus in Supplementary Figure 2.

RF signals were generated by a RIGOL^®^ DSG-830 function generator, passed through a digital TTL controlled RF crossover switch (MiniCircuit^®^, ZX80-D230-S+; with one pole on the switch connecting to a 5 Ohm ground cap, and the other connecting to the output of the function generator), and then on to an RF-58U coaxial cable. The TTL control allows a silent, active sham condition for the RF exposure to be set silently by the controlling software. This cable then connected to the grounding plane on the outside of the RF shielded tent. Another RG-58U cable connected to the inside of the grounding plane and terminated in the smaller active loop (∼ 0.25 m in diameter) in the RF source magnet loop antenna. The antenna was optimized to generate RF signals in the 30 – 80 MHz range using a tuning capacitor between the contacts of the larger, passive loop (∼1.2 m in diameter).

RF exposure levels were measured before and after each participant session using a Schwarzbeck Mess-Elektronik^®^ EFS-7101 near-field E-probe with the EW 7110 DC separator / pre-amplifier powering the probe and connecting to a Keysight N9321C spectrum analyzer. The E-field probe was connected via a RG-58U cable to the inner side of the grounding plane, and then via another RG-58U cable from the outer side of the grounding plane to the input of the EW 7110 DC separator and the spectrum analyzer. Thus, measurements of the ambient RF at different locations in the shielded tent relative to the source antenna could be performed with the tent fully sealed to match how the tent was fastened shut during experiments. Background measurements of both the electric and magnetic components of the RF present in the chamber were made. Additional spatial measurements were made to determine the E-field strength of the RF generated by the source antennae at different positions within the tent. Spot check measurements were also done with the H-field probe (Schwarzbeck Mess-Elektronik HFSH-7102B) at a sub-set of these positions.

---

**Supplementary Figure 1.**
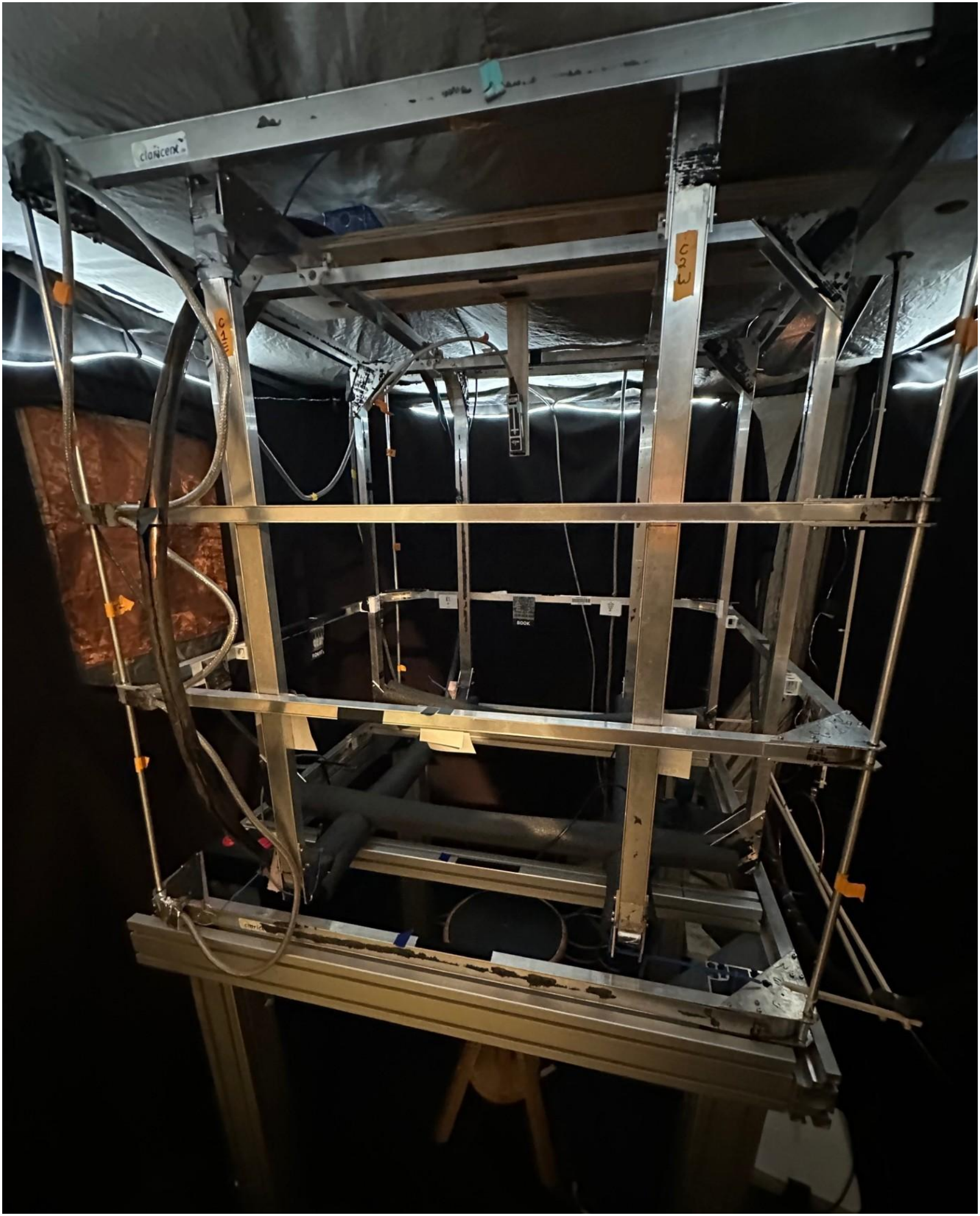
The task was conducted inside a RF-shielded, conductive fabric tent serving as a Faraday cage, similar to that described in Wang et al.^9^. Visual stimuli were presented on a monitor positioned outside the electrically shielded copper “window” of the tent, allowing participants to view moving dot patterns while remaining shielded from external electromagnetic noise.

**Supplementary Figure 2.**
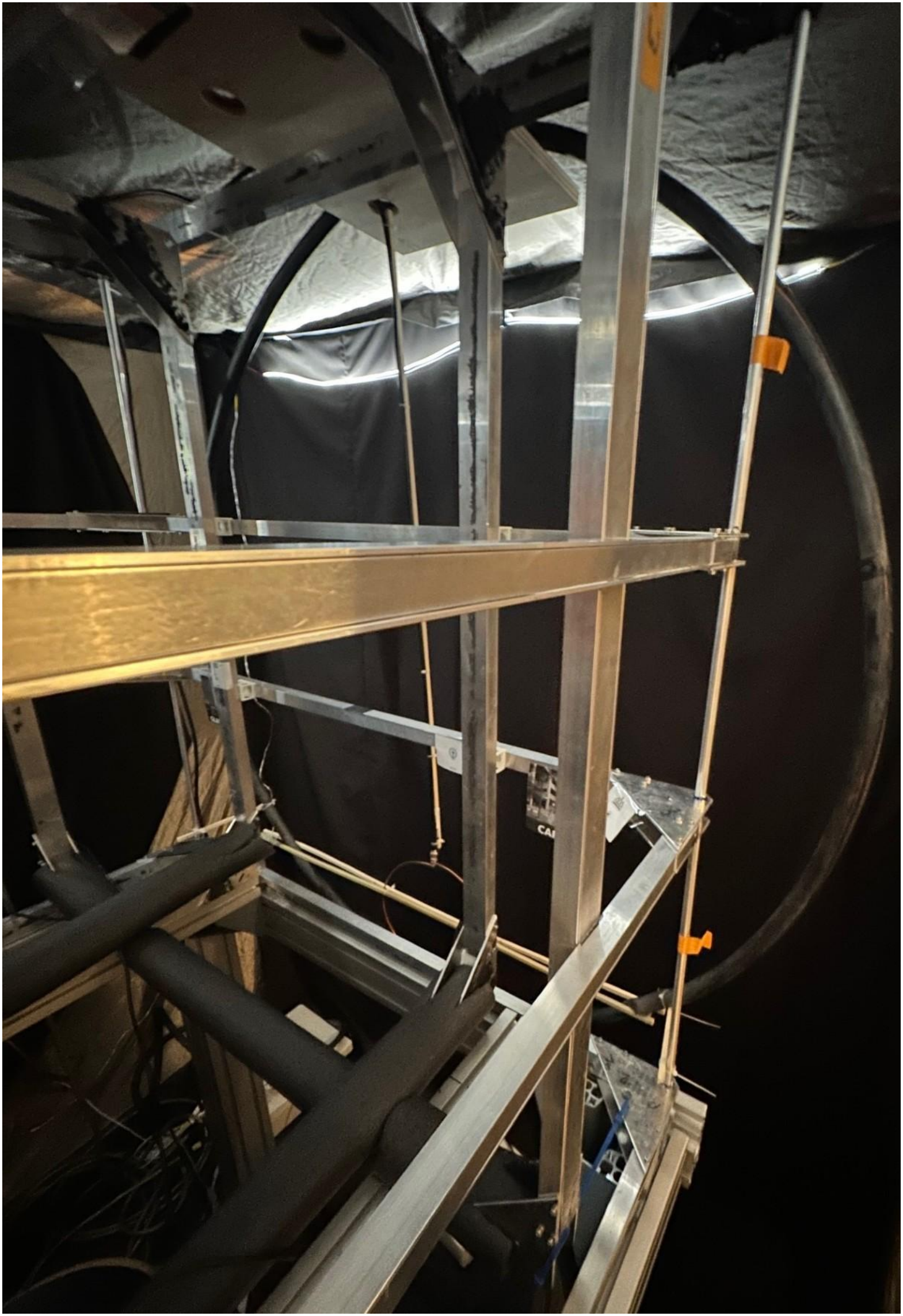
RF loop antenna used to deliver 40-MHz exposure in Experiment 2, showing the driven inner loop, capacitively tuned outer loop, and participant exposure region. **SS1.** We examined magnetic-field intensity for each participant–condition session across both experiments, using thresholds of ≤30 µT for the minimum, ≥50 µT for the maximum, and >3.7 µT for the standard deviation. Nine sessions fell to or below 30 µT; six of these also exceeded the variability threshold. In those six sessions, the low-field period lasted approximately 12.3 s at the beginning of the recording (before the task began), with no further readings at or below 30 µT after the first 13 s. In the other three sessions, intensity fell to or below 30 µT for only 2–14 ms. No session reached 50 µT. The first trial of every condition was excluded from the behavioral analyses, as, in this trial, the magnetic field direction transitioned from the ambient, background field direction to one of the two directions used in the experiment (135- or 45-degrees declination, 60 degrees inclination).

**Table SS1.**
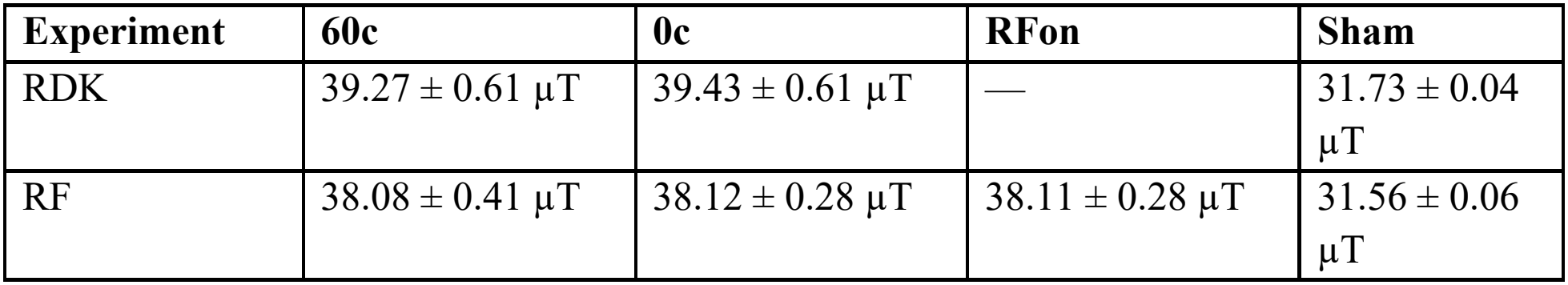
Magnetic Field Intensity.

## Extended Data

### Further Analyses

#### Extended Data 1. Experiment 1 Simulation Analyses

We simulated Experiment 1 a total of 10,000 times, replacing participants’ responses with random choices that were equally likely to be the same as or opposite to the magnetic field rotation direction. Each simulation retained participants’ trial counts and calculated the group mean *P*(opposite). Random responding never produced a mean as high as the observed 0c value (.554; *p* ≈ .0001) and reached the observed 60c value (.530) in only 25 simulations (*p* = .0026). The Sham value (.501) was readily produced by random responding (*p* = .483).

#### Extended Data 2. WSLS Analysis Across Experiments

Win–stay/lose–switch (WSLS) behavior was evaluated separately for each participant and condition. A response was classified as WSLS-consistent when the participant repeated the previous response following correct feedback (win–stay) or changed responses following incorrect feedback (lose–switch). For fixed-field trials, the feedback-defined correct response was inherited from the most recent valid sweep trial. For each participant-condition block, 10,000 permutations established the expected WSLS rate while preserving the observed stay/switch tendency and win/loss balance. WSLS excess was calculated as the observed WSLS proportion minus this block-specific permutation expectation. Two-sided permutation *p* values were corrected within each experiment using the Benjamini–Hochberg false-discovery-rate procedure. In Experiment 1, 9 of 64 participant-condition blocks survived correction, representing 7 of 24 participants. Significant effects occurred in four 0c blocks, four 60c blocks, and one Sham block. All reflected greater WSLS use than expected, with WSLS excess ranging from 11.7 to 19.6 percentage points. In Experiment 2, none of the 88 participant-condition blocks survived correction. Thus, individual-level WSLS behavior was evident in a subset of Experiment 1 participants but was not consistently observed across participants or replicated in Experiment 2.

However, because WSLS classification is mathematically coupled to opposite-to-sweep responding on eligible sweep transitions, associations between WSLS and either *P*(opposite) or sweep accuracy were not interpreted. Instead, we examined whether WSLS excess was related to a general right-response tendency. For each participant, *P*(right) was calculated from valid CW and CCW sweep trials. Participant-level correlations were calculated separately within each experiment, and secondary correlations were calculated within each condition, with Spearman correlations as sensitivity analyses and Holm-adjusted secondary correlations within each condition. WSLS excess values were not associated with *P*(right) in Experiment 1, *r*(22) = .047, *p* = .829, or Experiment 2, *r*(20) = .169, *p* = .451. The corresponding Spearman correlations were also nonsignificant, Experiment 1: ρ = .095, *p* = .659; Experiment 2: ρ = .261, *p* = .239. No condition-specific association survived Holm correction. These results provide no evidence that the detected WSLS effects simply reflected a general tendency to respond right.

In addition, to determine whether directional response biases were stronger during magnetic field rotations than during subsequent fixed-field periods, we calculated each participant’s difference-of-differences in right-response probability: (CCW − CW) − (Fixed-Right − Fixed-Left). Two-sided, participant-level *t*-tests against zero showed that, in the 0c condition, the sweep contrast (0.084) exceeded the fixed-field contrast (0.019), yielding a mean difference of 0.064, *t*(45) = 2.78, *p* = .008, 95% CI [0.018, 0.111]. This result remained significant after Holm correction across the three conditions (*p* = .024). The difference was not significant in 60c (*M* = −0.011), *t*(45) = −0.49, *p* = .630, or Sham (*M* = −0.034), *t*(37) = −1.16, *p* = .252. Thus, a stronger directional bias during sweep trials than during subsequent fixed-field trials was detected in 0c, but not in 60c or Sham.

